# DNA Secondary Structure as a Determinant of Protein–DNA Co-Condensate Material Properties

**DOI:** 10.64898/2026.12.15.774365

**Authors:** Hashini Ekanayake Mudiyanselage, Divya Kota, Huan-Xiang Zhou

## Abstract

Protein–DNA co-condensates mediate various processes including transcription. Relative to proteins, how DNA regulates condensate material properties remains poorly understood. Here we show DNA sequences can be designed—by forming distinct secondary structures—to determine the phases and tune the material properties of co-condensates with protamine, an arginine-rich disordered protein. UV melting and circular dichroism data confirm the expected secondary structures of three classes of designed sequences: (A) homodimerizing ssDNA constructs, comprising a 10- or 20-nt self-complementary core and 1- to 26-nt flanking tails, which become one strand of a duplex and overhangs, respectively, upon homodimerization; (B) hairpins, with a 10- or 11-bp stem and a 6- or 14-nt loop; (C) a 20-bp dsDNA construct with a 12-nt G-rich tract on one strand primed for G-quadruplex formation. The phases at 0.25 M KCl change from solid aggregates to liquid droplets for the homodimerizing series as the total overhang length increases above 5 nt; are aggregates for the hairpins; and droplets for the G-rich dsDNA. Overall, duplex and G-quadruplex regions favor aggregate formation, whereas single-stranded segments favor droplet formation. As single-strand length increases, condensates become more resistant to salt dissolution, implicating cation–π interactions between arginine side chains and nucleobases. Optical tweezers-directed measurements demonstrate that the fusion speed of protamine–DNA droplets decreases with both duplex and single-strand lengths. This study yields a framework linking DNA sequence and secondary structure to phase properties, revealing a new axis of nuclear condensate regulation and enabling the design of programmable protein–DNA condensates.

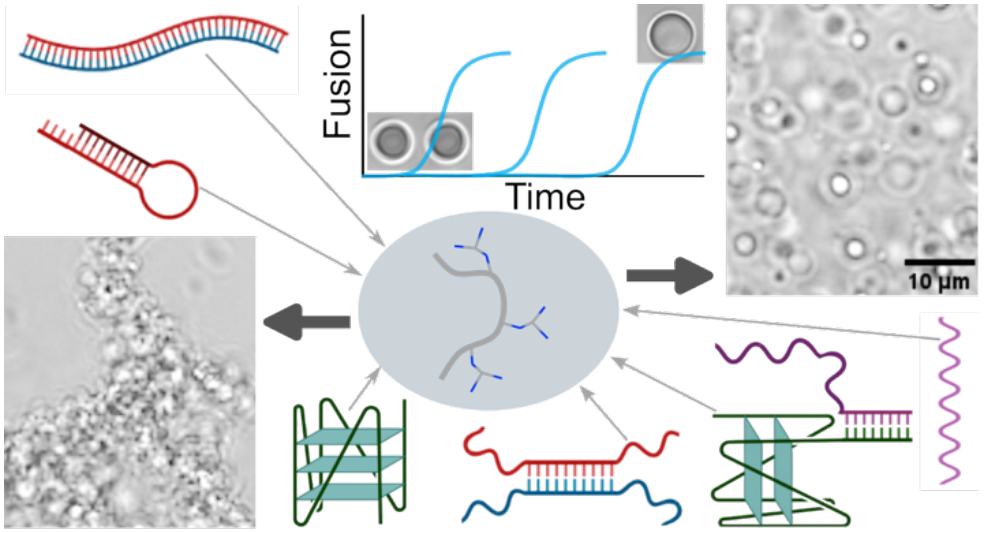

## INTRODUCTION

Biomolecular condensates formed via phase separation have emerged as a fundamental mechanism for the spatiotemporal organization of cellular biochemistry.^1–4^ Within the nucleus, the co-condensation of proteins with DNA generates compartments that serve as dynamic hubs for major genomic processes, including chromatin organization,^5–7^ transcription,^8–10^ and DNA repair.^11, 12^ Protein–DNA co-condensates span a continuum of phases—from liquid droplets to viscoelastic gels and solid-like aggregates^13–15^—with both these phases and internal properties regulated by DNA sequence and structure, intermolecular interactions, and environmental factors.^13, 15–19^ Deciphering the physical rules by which these variables dictate phase properties is central to chromatin biology because the latter are directly linked to genomic function.^20^ Liquid droplets exhibit rapid molecular rearrangement, fusion, and internal diffusion, enabling high enzymatic turnover and transcriptional activation when mediators and transcription factors co-condense on DNA.^8–10^ Conversely, amorphous, solid-like protein–DNA aggregates restrict molecular mobility, enabling cells to lock chromatin components in place and silence gene expression.^5, 6, 14^ DNA condensation mediated by protamine, an arginine-rich intrinsically disordered protein (IDP), provides a striking illustration of this functional duality: protamine drives double-stranded DNA (dsDNA) into solid-like aggregates and mechanically resilient tangles suited for extreme chromatin compaction in mature sperm,^21^ whereas the addition of single-stranded DNA (ssDNA)^22^ or counteracting proteins such as HMGB1^23^ shifts these assemblies into liquid droplets that permit chromatin remodeling during spermiogenesis.

The sequence grammar governing protein phase separation is now well established, with defined roles for aromatic content,^24^ charge patterning,^25^ and arginine (over lysine);^26^ protein sequence rules governing protein–DNA co-condensation—such as the arginine-to-lysine ratio in linker histones—are likewise emerging.^27^ In comparison, how DNA sequence regulates protein–DNA co-condensation remains far less understood. Two single-stranded homo-oligonucleotides, poly(dT) and poly(dA), when mixed with a protein, display varying phase behaviors: the polylysine–poly(dT) mixture has higher phase-separation propensity than the poly(dA) counterpart, as indicated by greater salt resistance;^28^ fluorescence recovery after photobleaching (FRAP) is 20-fold faster in protamine–poly(dT) droplets than in protamine–poly(dA) droplets.^29^ These variations were attributed to the difference in DNA chain flexibility, but the mechanistic pathway from this molecular property to phase properties is undefined. Beyond homo-oligonucleotides, emerging studies reported that phase properties depend on the nucleotide composition and sequence of DNA. For example, histone H1–ssDNA droplets with 33% GC fuse readily, whereas those with 50% GC fail to fuse;^30^ the pioneer transcription factor Klf4 forms co-condensates at sequence-specific sites on dsDNA.^16^ Interestingly, even an ostensibly nonspecific arginine-rich IDP exhibits nucleobase selectivity: all-atom molecular dynamics simulations show that protamine preferentially binds to guanines at the major groove— particularly at G-tracts, mediated by multidentate hydrogen bonding between the arginine side chain and guanine’s O6 and N7 atoms.^17^ Correspondingly, co-condensation experiments show increasing aggregation propensity at higher GC content and with guanine clustering. Yet these observations remain fragmented across disparate systems, without a unified framework explaining how DNA sequence and the attendant secondary structure systematically dictate the properties of protein–DNA co-condensates.

DNA secondary structure may serve as a mechanistic link between sequence and phase properties. Across protein–DNA systems, transitioning from unstructured ssDNA to canonical B-form dsDNA or non-canonical structural motifs profoundly alters co-condensate phase, phase-separation propensity, and internal dynamics. With cationic peptides, unstructured ssDNA constructs form liquid droplets whereas blunt-end duplexes form solid-like aggregates, and hairpin-forming and homodimerizing ssDNA constructs switch between the two phases at high duplex content.^18, 28, 31, 32^ Similarly, protamine forms droplets with ssDNA but aggregates with dsDNA,^21, 22, 29^ and a mixture of the two phases with a hairpin-forming sequence.^29^ Moreover, tuning the duplex content alters the phase-separation propensity and internal viscosity of co-condensates.^32^ Non-canonical DNA structures further modulate co-condensation: guanine-rich sequences fold into G-quadruplexes (GQs), which promote co-condensation with histone H1 while reducing droplet internal dynamics.^33^ Heterotypic phase separation of a GQ with a cationic peptide was suppressed by cytosine methylation via changing the GQ topology from parallel to antiparallel.^34^ For RNA GQs, disrupting GQ structures either converted aggregates with polylysine into droplets^35^ or reduced droplet-forming propensity with HMGB1.^36^ Despite these clear structure-dependent observations, prior studies invoked conflicting interpretations primarily based on backbone electrostatics and DNA chain mechanics. For instance, the shift from droplets to aggregates at high or full duplex content has been attributed variously to increased chain stiffness^28, 31, 32^ or higher charge density,^18^ whereas GQ-promoted condensation has been ascribed variously to higher local charge density,^33, 35^ intermolecular GQ self-association,^35^ or specific recognition of loop and flanking regions.^36^ How DNA secondary structure microscopically governs protein–DNA interaction modes and resultant condensate properties therefore remains unresolved.

Ultimately, intermolecular interaction strength and valency are the universal determinants of phase-separation propensity, condensate phase, and material properties.^37^ While salt bridging between protein basic residues and DNA backbone phosphates is well recognized, interactions with nucleobases may play even more important roles in driving protein–DNA co-condensation. We hypothesize that different DNA secondary structures each favor a distinct mode of base interaction with protein residues, in particular arginine, and these modes result in varying phase behaviors. This hypothesis was motivated by our previous work, in which all-atom molecular dynamics simulations revealed that the arginine side chains of protamine form multidentate, edge-on hydrogen bonding with nucleobases of dsDNA, either on the same strand (“clamp”) or on opposite strands (“wedge”).^21^ This mode of interaction—in line with an early prediction purely based on chemical structures of nucleobases and amino-acid side chains^38^ and analyses of protein–dsDNA co-crystal structures^39, 40^—was regarded as the origin of the hyperstability of protamine-condensed dsDNA structures (tangles and aggregates in single-molecule and bulk experiments, respectively). With unstructured ssDNA, arginine can instead form face-centered π–π and cation–π interactions with exposed nucleobases. This mode of interaction is weaker than edge-on hydrogen bonding,^41, 42^ explaining why protamine-condensed ssDNA appears as a soft “bridge” pattern in single-molecule experiments and liquid droplets in bulk experiments.^22^ With GQ, we expect an arginine-rich IDP like protamine to form multivalent arginine–π capping, in which several neighboring arginine side chains pack against the top or bottom G-tetrad of the GQ, generating strong protein–DNA crosslinks.

Salt bridges, hydrogen bonds, and π–π and cation–π interactions are sensitive to salt screening, but to different degrees.^17, 43, 44^ In particular, arginine-mediated cation–π interactions have less of a purely electrostatic component and thus are much less sensitive to salt screening than salt bridges. Salt dissolution thus reveals the relative stability of protein–DNA condensates and possibly even the dominant mode of intermolecular interactions.^17, 23^ Indeed, prior studies demonstrate diverse salt-dependent phase behaviors across nucleic acid lengths, sequences, and secondary structures. With cationic peptides, elongating either single-strand or duplex length (or doubling the total length via homodimerization) elevates the salt concentration required for condensate dissolution.^18, 31, 32^ At fixed chain length, sequence and secondary structure further reshape salt responses: between two unstructured homo-oligonucleotides, as noted above, polylysine–poly(dT) droplets show greater salt resistance than the poly(dA) counterparts.^28^ For canonical dsDNA condensed by cationic peptides, at elevated salt but before complete dissolution, aggregates formed at low salt convert to isotropic^18^ or liquid-crystalline^28^ droplets, while liquid-crystalline droplets convert to isotropic droplets,^31^ with dsDNA and ssDNA constructs exhibiting comparable dissolution salt concentrations.^18, 31^ On the other hand, at fixed chain length, salt resistance decreases with increasing duplex content.^32^ Finally, GQ folding substantially increases salt resistance compared to unstructured single strands, blunt-end duplexes, or GQ-disrupted mutants.^33, 35^

Guided by the hypothesis on DNA secondary structure-specific interaction modes, here we studied the co-condensation of a single protein, protamine, with DNA constructs spanning various secondary structures, including an unstructured single strand, a blunt-end duplex, homodimers, hairpins, a GQ, and a duplex-GQ construct. Overall, condensate phases switch from aggregates to droplets at longer single-strand lengths. In addition, condensate’s resistance to salt dissolution rises with single-strand length but falls with duplex length; salt resistance is particularly high with GQ and decreases with the addition of a duplex and a single strand. Lastly, among droplet-forming constructs, fusion speed decreases with both duplex and single-strand lengths. These observations as well as scattered results in prior studies can be explained by DNA secondary structure-specific interaction modes. These findings have broad implications for the functional regulation of nuclear condensates and the engineering of protein–DNA condensates.

## RESULTS

We previously showed that protamine condenses dsDNA into aggregates but ssDNA into liquid droplets.^21, 22^ To systematically characterize the role of DNA secondary structures in co-condensation with protamine, here we designed three classes of DNA sequences to form distinct secondary structures (Figure 1A). (1) Homodimerizing ssDNA. When we mixed protamine with additional ssDNA sequences, we observed droplets in some cases but aggregates in other cases (Figure S1). Sequence analysis by IDT OligoAnalyzer (https://www.idtdna.com/calc/analyzer) found that the aggregate-forming sequences contain long self-complementary regions, resulted in homodimers. Vieregg et al.^18^ also found that self-complementary regions favor aggregate formation. To help distinguish the effects of the self-complementary regions and the flanking segments, the homodimerizing constructs include two series (Tables S1). The first, dubbed “10+X”, comprises a 10-nt self-complementary core and X = 5 to 30 flanking nt, 4 of which are at the 5′-terminus and the remaining ones are at the 3′-terminus. The second, “20+X” series has the same configuration except that the self-complementary core is expanded to 20 nt. Upon homodimerization, the self-complementary core of each monomer becomes one strand of a central duplex region while the flanking sequences become overhangs. (2) Hairpin-forming ssDNA (Tables S2). In other studies, DNA hairpins co-condensed with various proteins into droplets,^31^ a mix of droplets and aggregates,^29^ or either one of these phases depending on the relative lengths of single-stranded and duplex regions.^18^ Our designs include two sequences: one (“6nt loop”) with a 10-bp stem, a 6-nt loop, and a 4-nt 5′-overhang; in the other (“14nt loop”, the stem increases to 11-bp and the loop increases to 14-nt. (3) GQ-forming DNA (Tables S3). In other studies, different proteins condensed intramolecular GQs formed by ssDNA (or RNA) into droplets^33, 36^ or aggregates.^35^ Our study includes a 24-nt GQ-forming single-stranded sequence from the c-MYC promoter region^45^ (“c-MYC” hereafter) and a 20-bp dsDNA construct (“G-rich”) where Strand 1 is G-rich and the 12 nt on the 5′ end is predicted^46^ to form a two-layer GQ, leaving a 8-bp duplex and a 12-nt single-stranded tract on the opposite strand.

**Figure 1.**
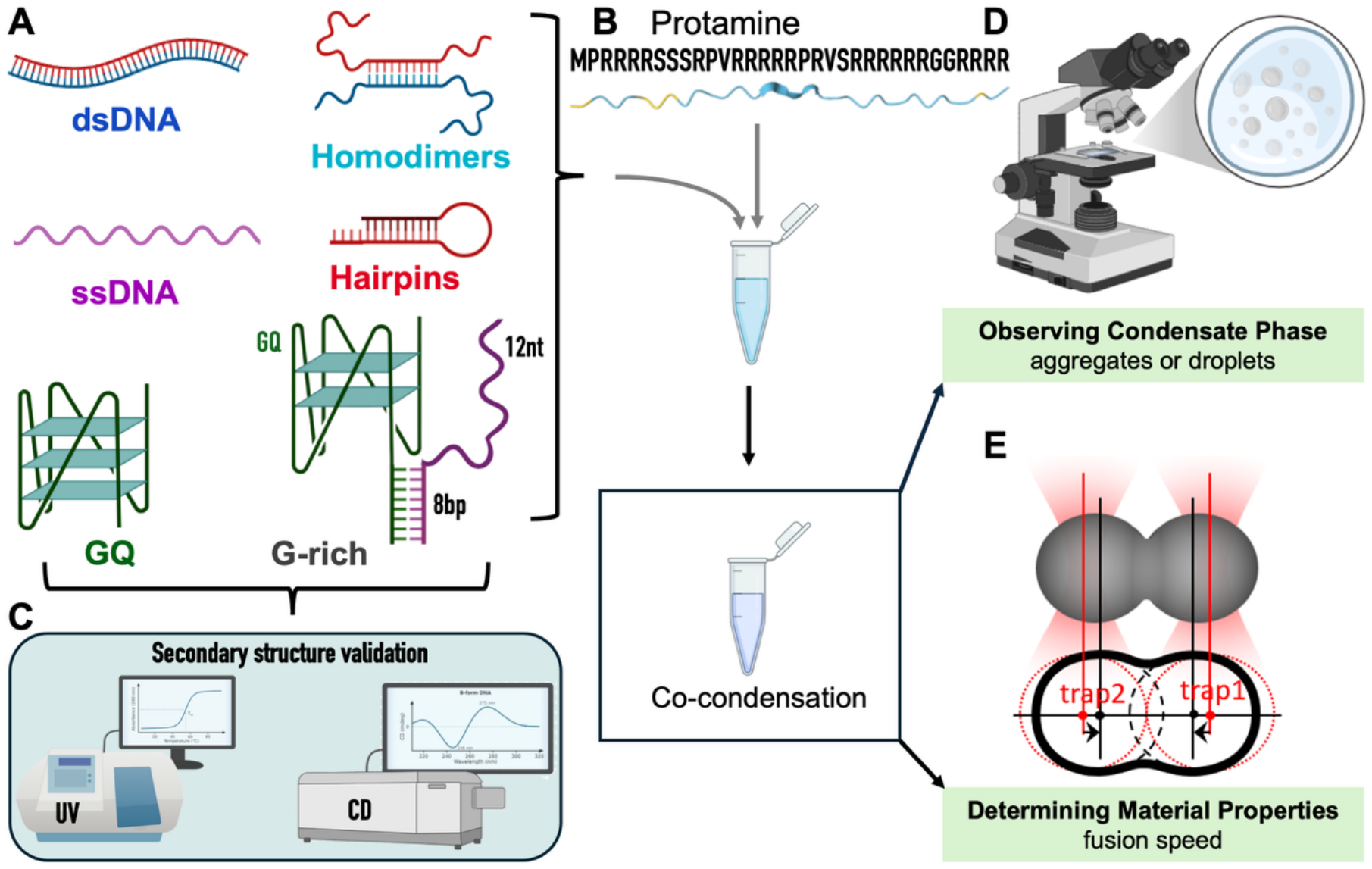
Design of DNA secondary structures for the regulation of co-condensate properties. (A) Schematics of DNA secondary structures. (B) Protamine sequence and mixing with DNA for co-condensation. (C) Verification of secondary structures. (D) Observation of condensate phase. (E) Determination of material properties.

While previous studies involved different proteins, here we pair the same protein, i.e., the highly arginine-rich (21 out of 33 residues) disordered protamine (Figure 1B), with DNA constructs that form different secondary structures to study co-condensation properties. For each designed DNA construct as well as a 25-bp blunt-end duplex (“25bp”), a 32-nt unstructured, single-stranded oligonucleotide (“32nt”), and the GQ-forming “c-MYC”, we first confirmed the expected secondary structure by UV melting and circular dichroism (CD) spectroscopy (Figure 1C). After mixing with protamine (Figure 1B), we determined the state and phase boundary of the resulting co-condensate by brightfield microscopy and UV absorbance (Figure 1D) and measured the corresponding material properties using optical tweezers (OT)-based micro-rheology (Figure 1E).

### UV and CD Data Confirm Designed DNA Secondary Structures

Figure 2A–C displays the UV melting curves of 25bp, 32nt, and 10 designed DNA constructs, all at a 20 µM concentration in 10 mM sodium phosphate buffer (pH 7.4) plus 0.25 M KCl. The first two are used as references for interpreting the results of the designed constructs. 25bp has a very sharp transition reflecting the dissociation of the two strands; fitting to a two-state model (eq [1]) yields a high melting temperature (*T*_m_), 72.81 ± 0.07 °C, and a large apparent melting enthalpy (Δ*H*_app_), 128.7 ± 3.3 kcal/mol (Table S4), in accordance with the sharp transition. These values agree well with those predicted by nearest-neighbor thermodynamics with salt correction:^47, 48^ *T*_m_ = 71.8 °C and Δ*H*_app_ = 129.7 kcal/mol. In contrast, 32nt (with an A-rich sequence; Table S1) has a very gradual transition corresponding to base unstacking.^49^ Fitting yields a moderate *T*_m_ of 40.2 ± 8.5 °C and a low Δ*H*_app_ of 9.4 ± 1.9 kcal/mol. This low value confirms the absence of cooperative intramolecular secondary structure, and is consistent with the counterpart, 9.0 ± 1.0 kcal/mol, measured for poly(dA).^49^

**Figure 2.**
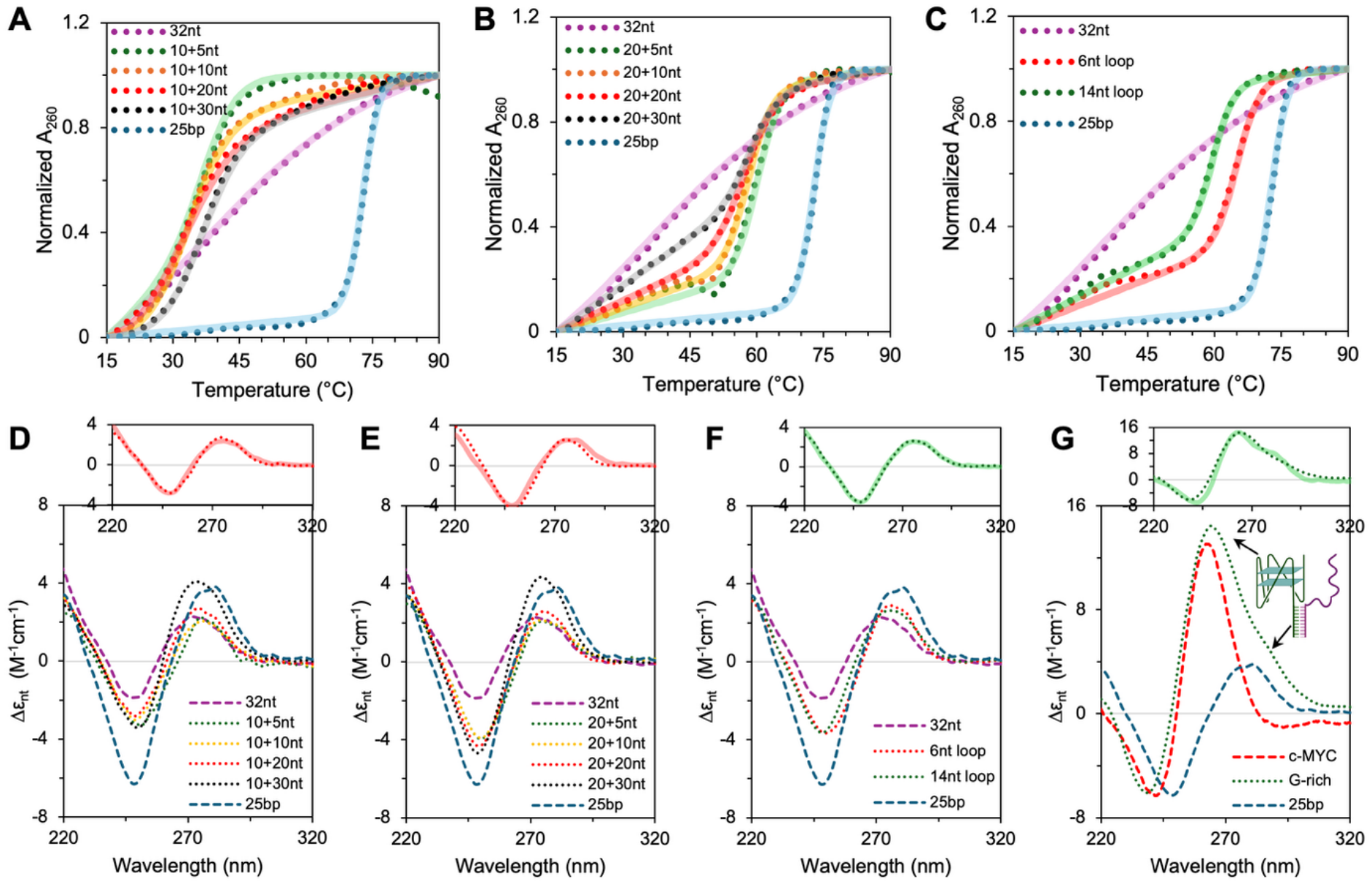
UV melting curves and CD spectra of reference and designed DNA constructs. (A) UV melting curves of the 10+X series. (B) UV melting curves of the 20+X series. (C) UV melting curves of the hairpin sequences. In (A–C), results for the 25bp and 32nt references are also plotted; all melting curves (dotted curves) were acquired with 20 µM DNA in 10 mM sodium phosphate buffer (pH 7.4) plus 0.25 M KCl, and fit to eq (1) (solid curves). (D) CD spectra of the 10+X series. (E) CD spectra of the 20+X series. (F) CD spectra of the hairpin sequences. In (D–F), results for the 25bp and 32nt references are also plotted. (G) CD spectra of the G-rich sequence and 25bp and c-MYC GQ; the latter two are used as references. Top subpanels in (D–G): fits of 10+20nt, 20+20nt, 14nt loop, and G-rich to a linear combination of the references (solid curves). For CD measurements, DNA concentrations were 5 µM for 25bp, c-MYC, and G-rich and 10 µM for all other constructs.

The melting curves of the 10 designed DNA constructs all exhibit intermediate sharpness between the two references. For the 10+X series (Figure 2A), fitting to the two-state model yields *T*_m_ around 35 °C and Δ*H*_app_ around 40 kcal/mol (Table S4). These values match well with nearest-neighbor predictions using the self-complementary core sequence: *T*_m_ = 34.9 °C and Δ*H*_app_ = 44.5 kcal/mol, confirming homodimerization. In comparison, the 20+X series (Figure 2B) has higher values for both *T*_m_, around 60 °C, and Δ*H*_app_, around 75 kcal/mol (Table S4), corresponding to the increase in duplex length from 10 bp to 20 bp. Nearest-neighbor predictions using the self-complementary core sequence are *T*_m_ = 56.6 °C and Δ*H*_app_ = 96.9 kcal/mol. The discrepancy between measured and predicted Δ*H*_app_ can be attributed to a small fraction of a hairpin structure (with a 8-bp stem and a 4-nt loop).

The two hairpin-forming sequences have the sharpest transitions among the 10 designed constructs (Figure 2C), with *T*_m_ at 65 and 60 °C and Δ*H*_app_ at 89 and 95 kcal/mol (Table S4). Nearest-neighbor predictions for hairpin melting are *T*_m_ = 64.4 °C and Δ*H*_app_ = 68.8 kcal/mol for the 6nt-loop design and *T*_m_ = 62.1 °C and Δ*H*_app_ = 79.4 kcal/mol for the 14nt-loop design. The predictions correctly capture the difference in Δ*H*_app_, due to an extra bp in the 14nt-loop sequence, but underestimate their magnitudes, likely due to the limitation of assumed additivity of stem and loop contributions and the sparsity of training data. Based on recent retraining using a larger dataset,^50^ the predicted melting enthalpies increase moderately to 74.4 and 86.7 kcal/mol, respectively, for the two designs. A pre-transition shoulder perhaps suggests a small fraction of a bubble-duplex from homodimerization.

CD data validate the foregoing secondary structure assignments (Figure 2D-F). As a reference, 25bp has a strong negative peak around 245 nm and a strong positive peak around 275 nm, typical of canonical B-DNA. In comparison, these peaks are much reduced for 32nt, arising from transient base stacking. The CD spectra of the 10+X series, 20+X series, and hairpin sequences fall between the two references. Indeed, the CD spectra of these constructs can be explained by a linear combination of the 25bp and 32nt references (Figure 2D-F, top sub-panels). The CD spectrum of the G-rich dsDNA construct differs from that of canonical B-DNA in three respects: the negative peak is blue-shifted to 238 nm; a very prominent new positive peak emerges at 264 nm; as a result, the 275-nm peak is only discernible as a shoulder from 280 to 300 nm (Figure 2G). The first two features are indicative of GQ, as confirmed by the CD spectrum of the prototypical c-MYC GQ. The shoulder above 280 nm suggests the presence of B-DNA, attributable to the 8-bp duplex. The CD spectrum of the G-rich construct can be explained by GQ below 274 nm and by a combination and GQ and B-DNA above 274 nm (Figure 2G, top).

### DNA Secondary Structure Dictates the Phases of Protamine–DNA Co-Condensates

We mixed protamine with each DNA construct at their charge-neutralizing molar ratio in 10 mM sodium phosphate buffer (pH 7.4) plus 0.25 M KCl to observe the resulting co-condensate phase. The protamine concentration was fixed at 100 µM; the corresponding DNA concentration ranged from 42 to 140 µM. Figure 3 displays brightfield images of these co-condensates.

**Figure 3.**
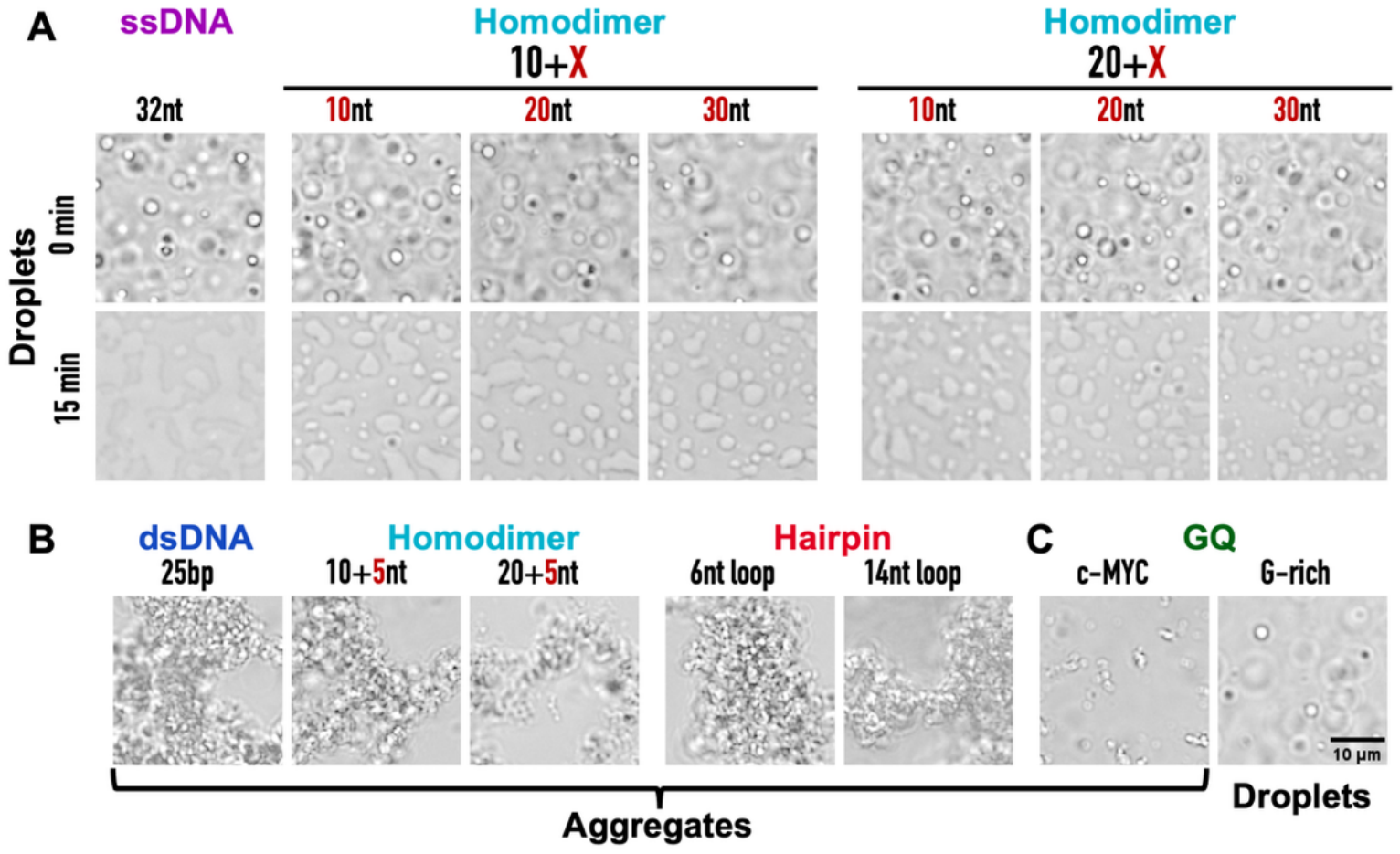
Brightfield images showing liquid droplets or amorphous aggregates formed by protamine–DNA mixtures. (A) Droplet-forming DNA constructs: 32nt; 10+X and 20+X series with X ≥ 10. The first row of images was taken immediately after mixing whereas the second row was taken 15 min later. (B) Aggregate-forming DNA constructs: 25bp; 10+5nt and 20+5nt; hairpins. (C) c-MYC GQ forms aggregates but G-rich dsDNA forms droplets. In each sample, 100 µM protamine was mixed with the DNA construct (42 to 140 µM) at their charge-neutralizing molar ratio in 10 mM sodium phosphate buffer (pH 7.4) plus 0.25 M KCl.

As references, 25bp forms amorphous aggregates whereas 32nt forms round droplets, similarly to previous reports.^21, 22, 29^ For both the 10+X and 20+X series, the constructs with the shortest total length, X = 5 nt, of overhangs form aggregates, indicating dominance of the duplex regions. With higher total overhang lengths, the constructs in these series form droplets, now suggesting dominance of the single-stranded segments. In these samples, droplets settle under gravity and fuse and collapse into puddles on the slides after 15 min (Figure 3A, second row). The extent of collapse is a measure of the easiness of fusion. Settled 32nt droplets appear as large puddles, reflecting ready fusion. Within each series, as X increases, the tendency of puddle formation diminishes and the fraction of small round droplets expands, indicating growing resistance to fusion. Between the two series, less fusion in the one with a longer duplex region (i.e., 20+X) was also discernible.

Both hairpin ssDNA constructs form aggregates at 0.25 M KCl (Figure 3B). However, as shown below (Figure 4), 14nt loop converts to droplets at higher KCl, reflecting the droplet-inducing effect of the longer loop. c-MYC GQ forms aggregates with protamine, but the G-rich dsDNA construct forms droplets (Figure 3C), attributable to the effect of the single-stranded tract on the opposite strand.

**Figure 4.**
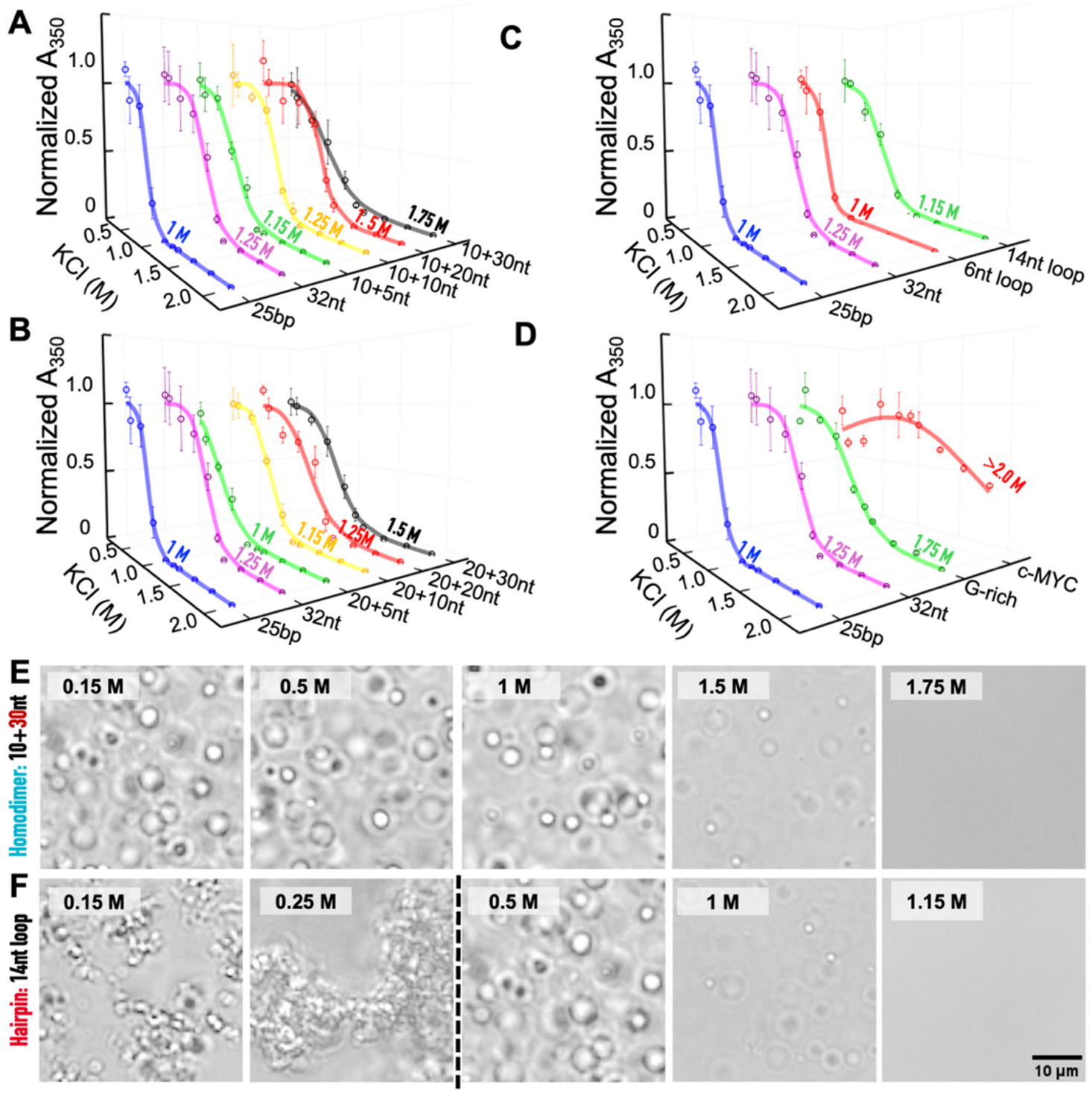
Dissolution of protamine–DNA co-condensates by KCl, probed by absorbance at 350 nm (A_350_) and by brightfield imaging. (A–D) Normalization A_350_ for the 10+X and 20+X series, hairpins, and GQ-forming constructs; results for 25bp and 32nt are included for reference. Error bars represent standard deviations among four replicate measurements. (E, F) Brightfield images of 10+30nt homodimer and 14nt-loop hairpin; the latter shows a transition from aggregates to droplet at 0.5 M KCl. Samples were prepared by mixing 100 µM protamine with DNA constructs (42 to 140 µM) at their charge-neutralizing molar ratio in 10 mM sodium phosphate buffer (pH 7.4) plus KCl at indicated concentrations.

We also determined the phase diagrams for six constructs in the 10+X or 20+X series with protamine at 0.25 M KCl, with phase boundaries measured by absorbance at 350 nm (A_350_) and validated by brightfield imaging (Figure S2). Within each series, as X increases, the left phase boundary shifts to lower DNA concentration on a molar oligonucleotide basis. This shift is in line with a lower DNA concentration required to neutralize the charges of protamine at a fixed concentration. However, charge neutralization is not strictly required, as the phase-separated region spreads far from the charge-neutralization line in both directions. Individual droplets or aggregate particles may maintain near charge neutrality by the out-of-proportion partition of protamine and DNA and by the presence of counter ions. Still, as X increases, the lower boundary of the phase-separated region recedes toward the charge-neutralization line, indicating less tolerance of charge imbalance.

### Salt Dissolution of Co-Condensates Implicates an Order of Salt Sensitivity: Salt Bridges > Hydrogen Bonds > Cation–π Interactions

Salt dissolution can reveal the relative stability of protein–DNA condensates and possibly even the mode of intermolecular interactions.^17, 23^ Indeed, co-condensates of the 25bp and 32nt references with protamine are dissolved at different KCl concentrations: 1.0 and 1.25 M, respectively (Figures 4A–D and S3A, B). We attribute the high salt resistance of 32nt to the low salt sensitivity of cation–π interactions between arginine side chains of protamine and exposed nucleobases of the single-stranded sequence—relative to salt bridges with backbone phosphates. As edge-on hydrogen bonds play a prominent role in protamine–dsDNA co-condensation,^17, 21^ the lower salt resistance of 25bp further suggests that such hydrogen bonds are also more sensitive to salt screening than cation–π interactions. With arginine as the partner, salt sensitivity thus follows the order salt bridges > hydrogen bonds > cation–π interactions.

Consistent with the above order, within both the 10+X and 20+X series, as the total single-stranded length X increases, salt resistance correspondingly strengthens, with the condensate-dissolution salt rising from 1.15 M for 10+5nt to 1.75 M for 10+30nt and from 1.0 M for 20+5nt to 1.5 M for 20+30nt (Figures 4A, B and S3C-J). Between the two series, the latter (i.e., 20+X) shows weaker salt resistance, due to a higher duplex-to-single strand ratio and a larger number of backbone phosphates. The pattern in the 10+X (or 20+X) series is replicated by the two hairpins, with the dissolution salt increasing from 1.0 M for the shorter loop to 1.15 M for the longer loop (Figures 4C and S4K, L). The dependence of the dissolution salt on total duplex and single-strand lengths is well modeled by a parsimonious three-parameter Gaussian-linear function (Figure S4).

Aggregates formed by c-MYC GQ exhibit the strongest salt resistance, withstanding even 2 M KCl (Figures 4D and S5A). K^+^ ions facilitate GQ formation by coordinating within the G tetrad core and promoting tetrad stacking.^51^ For c-MYC GQ, A_350_ initially increases, reaching a maximum at 1 M KCl, and then decreases but does not vanish even at 2 M KCl. This exceptional salt resistance can be explained by multivalent arginine–π capping. In comparison, for the G-rich construct comprising a GQ, a duplex, and a single-stranded tract, droplets are dissolved at 1.75 M KCl (Figures 4D and S5B).

We confirmed the absorbance data by brightfield imaging. As illustrated by the results for 10+30nt (Figure 4E), droplets progressively decrease in number at increasing KCl concentration, and finally disappear at 1.75 M KCl. Interestingly, co-condensates of 14nt-loop hairpin with protamine switch from aggregates to droplets as the KCl concentration is increased to 0.5 M, and are eventually dissolved at 1.15 M KCl (Figure 4F). In comparison, no switchover from aggregates to droplets is observed with the 6nt-loop hairpin, highlighting the droplet-inducing effect of the longer loop as already noted.

One possibility that KCl dissolves condensates is through melting DNA secondary structures. To rule out this possibility, we acquired CD spectra at 2 M KCl, which are essentially the same as the counterparts at 0.25 M KCl (Figure S6).

### Fusion Speed of Protamine–DNA Droplets Decreases with Both Duplex and Single-Strand Lengths

In a previous study, the fusion speed of protamine-32nt droplets was reduced when a quarter of 32nt was replaced with 25bp, with the inverse speed increasing from 0.90 to 1.14 s/µm.^22^ These results demonstrate that DNA secondary structure is a determinant of fusion speed, but do not tell us how duplex and single-strand lengths change fusion speed. We performed the analogous OT-directed fusion speed measurement (Figure 5A) for all the droplet-forming protamine–DNA mixtures reported above. By determining the fusion time (τ_f*u*_) for droplet pairs of a range of equal radii (*R*), we obtained the inverse fusion speed τ_f*u*_/*R* (Figure 5B).

**Figure 5.**
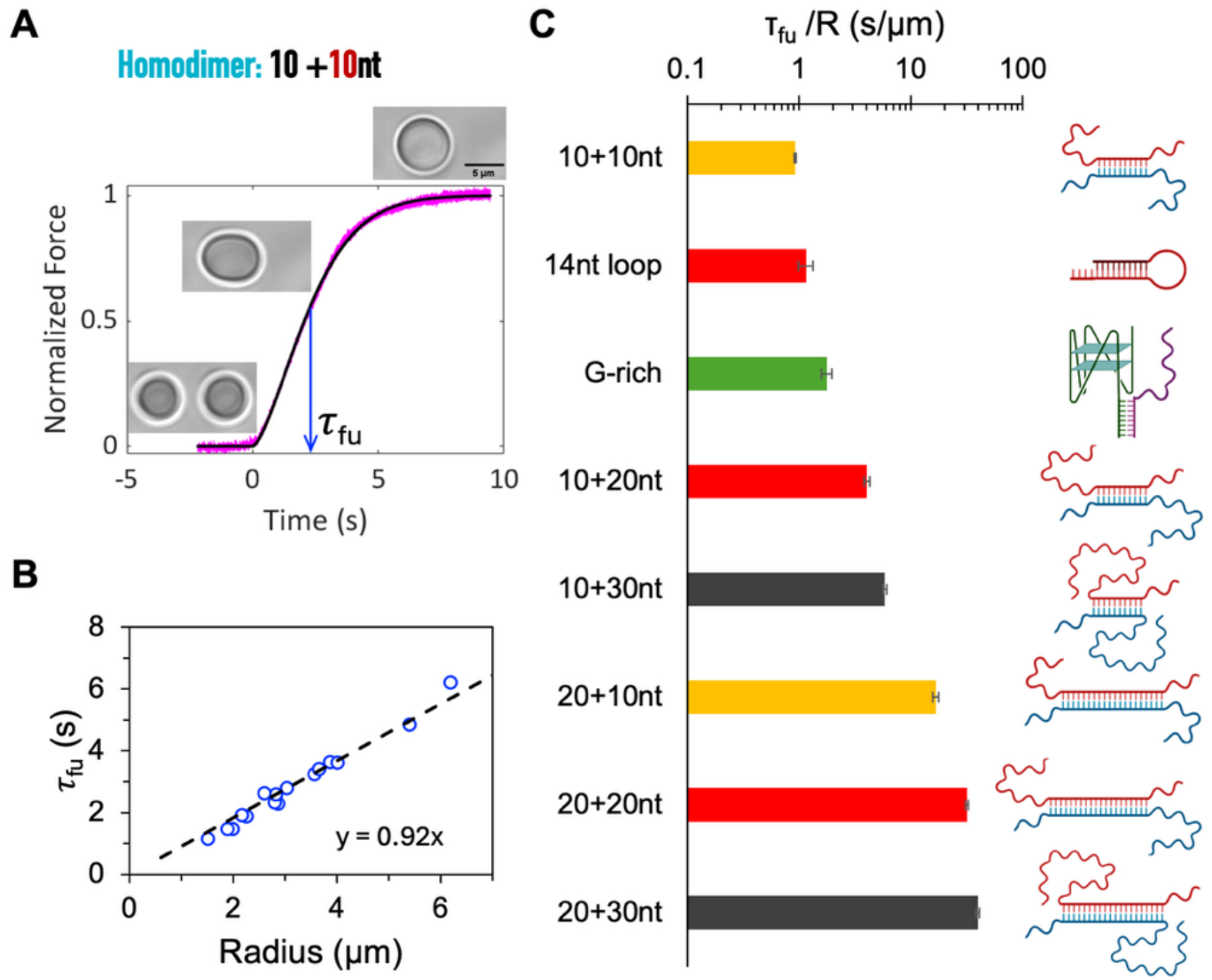
OT-directed droplet fusion. (A) An illustrative fusion progress curve (magenta trace) of two equal-sized droplets formed by protamine and 10+10nt. A fit to eq (3) is displayed at the black curve to yield the fusion time τ_f*u*_. Brightfield images before, during, and after fusion are overlaid. (B) Proportional relation between τ_f*u*_ and pre-fusion droplet radius *R*. Each circle represents a fusion event; a line displays the proportional relation, with the slope representing the inverse fusion speed. (C) Inverse fusion speeds of droplet-forming DNA constructs. Error bars represent the standard errors in τ_f*u*_/*R* from proportional fits illustrated in panel (B) (see Figure S7 for all raw data and fits). Samples were prepared by mixing 100 µM protamine with DNA constructs (42 to 140 µM) at their charge-neutralizing molar ratio in 10 mM sodium phosphate buffer (pH 7.4); KCl was present at 0.5 M for 14nt loop and 0.25 M for all others.

The τ_f*u*_ vs. *R* data are reported in Figure S7 and the resulting inverse fusion speeds are summarized in Figure 5C. Within the 10+X series, the inverse fusion speed grows progressively from 0.92 s/μm for 10+10nt to 5.84 s/μm for to 10+30nt. The corresponding values for the 20+X series are ~10 times longer, from 16.71 s/μm for 20+10nt to 39.55 s/μm for 20+30nt. These results show that fusion slows down as either duplex or single strand in a DNA construct increases in length. The lengthening of either region increases the valency of the DNA molecule and thereby slows the dynamics of the protamine–DNA interaction networks, leading to slower fusion. The inverse fusion speeds of the 14nt-loop hairpin (at 0.5 M KCl) and the G-rich GQ-forming dsDNA construct are 1.16 and 1.78 s/μm, respectively, which fall between the counterparts of 10+10nt and 10+20nt, as the duplex regions of all these constructs have similar lengths (8 to 11 bp) and the single-strand segments of the hairpin and GQ constructs, at 18 and 12 nt, are bracketed by those of 10+10nt and 10+20nt. The dependence of the inverse fusion speeds of seven DNA constructs on total duplex and single-strand lengths is accurately modeled by a four-parameter cubic-logarithmic function (Figure S8). The GQ construct also fits the model if each nt in the GQ is assumed to be equivalent to 1.29 nt in a duplex, which suggests that protamine–GQ interactions are stronger than protamine–duplex interactions.

## DISCUSSION

In this study, we mixed arginine-rich protamine with designed DNA constructs to investigate how DNA secondary structures regulate co-condensate phases and material properties. Duplex and GQ favor solid-like aggregates whereas single strand favors liquid droplets; consequently the phase can be tuned by the secondary structure contents. Secondary structures also exhibit a defined order in condensate’s resistance to salt dissolution: duplex < single strand < GQ. Among droplet-forming constructs, fusion speed decreases with both duplex and single-strand lengths.

While arginine’s salt bridging with backbone phosphates is universal to all DNA molecules, its interactions with nucleobases show secondary structure-specific modes: face-centered cation–π interactions with single strand, edge-on multidentate hydrogen bonding with duplex, and multivalent arginine–π capping with GQ (Figure 6A). On a per arginine basis and at medium salt, the strengths of these interactions follow the order: salt bridging < cation–π interactions < hydrogen bonding < arginine–π capping.^17, 41, 42^ However, they follow a different order in salt resistance: salt bridging < hydrogen bonding < cation–π interactions < arginine–π capping. These physicochemical distinctions underlie the regulation of condensate phases and material properties by DNA secondary structure composition. For DNA constructs comprising duplex and single-stranded regions—including homodimers and hairpins—the phase boundary between aggregates and droplets, salt dissolution, and droplet fusion speed can be modeled by two simple parameters: the total duplex and single-strand lengths (Figures S4, S8, and 6B-D). DNA constructs with ≥ 20 nt in duplex form aggregates with protamine when the single-strand length is < 18 nt, reflecting the dominance of strong edge-on multidentate hydrogen bonding. The condensate phase switches to droplets at longer single-strand lengths, due to moderation of intermolecular networks by face-centered cation–π interactions. For both aggregates and droplets, salt resistance rises with single-strand length but falls with duplex length, as the corresponding cation–π interactions and edge-on hydrogen bonds, respectively, have strong and medium sensitivities to salt. Among droplets, fusion speed slows when either duplex or single strand increases in length, because the resulting higher valency retards the reconfiguration of intermolecular networks. The presence of GQ adds another dimension, and hence more options for fine-tuning phases and material properties of protamine–DNA co-condensates (Figure 6E).

**Figure 6.**
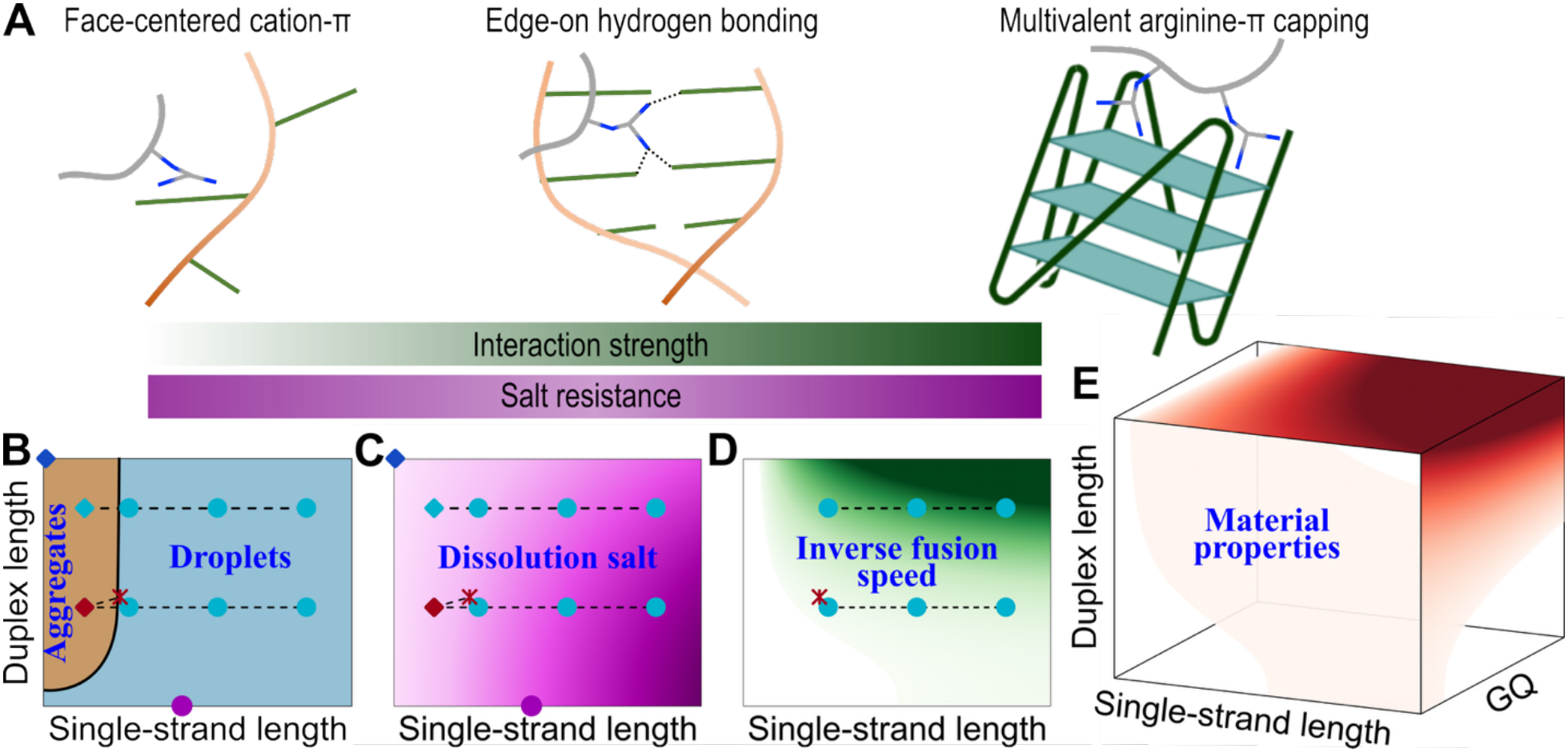
Distinct interactions with protamine’s arginines explain how DNA secondary structures regulate co-condensate phases and material properties. (A) Illustration of arginine interactions with bases on single strand, duplex, and GQ. Dependences of (B) phase boundary, (C) dissolution salt, and (D) inverse fusion speed on total duplex and single-strand lengths. (E) GQ adds a new dimension to the regulation of material properties by DNA secondary structures.

Our emphasis on interactions with nucleobases in regulating protein–DNA co-condensation—via DNA secondary structure-specific modes—marks a distinct shift from physical factors prevalent in the current literature. Disparate factors, notably the differences in phosphate charge density and in chain flexibility between single strand and duplex, have been invoked in previous studies, resulting in conflicting explanations for experimental observations. Vieregg et al.^18^ proposed charge density as the primary determinant of condensate phase and explicitly ruled out chain flexibility, whereas Shakya and King^28^ identified the latter as the driver of phase behavior. Similarly, increased chain flexibility was cited by Katzir et al.^32^ for the transition from aggregates to droplets at higher single-strand content and by Leicher et al.^30^ for the slower fusion of H1–ssDNA droplets compared to H1–dsDNA droplets. In contrast, Asnicar et al.^31^ contended that chain flexibility sped up the fusion of cationic peptide–ssDNA droplets relative to their dsDNA counterparts, while also pointing to charge density for differences in salt resistance. The cationic residues in the proteins of these studies are either lysine only or a mix of lysine and arginine, rather than arginine only as in protamine. With lysine instead of arginine as the partner, interactions with nucleobases are less dominant over interactions with backbone phosphates, but accounting for them—based on the new understanding from the present study (as illustrated in Figure 6)—enables an unified explanation of the dependences of co-condensate properties on DNA secondary structure observed in previous studies.

i. *Condensate phase*. Similar to the phase diagram in Figure 6B, several studies reported a transition from aggregates to droplets at higher single-strand content, involving DNA constructs spanning various secondary structures, including unstructured single strands, blunt-end duplexes, homodimers, and hairpins.^18, 28, 29, 32^ This transition occurred at single-strand and duplex length combinations near the boundary in Figure 6B, and arises because protein–dsDNA interactions—via both salt bridging with phosphates and edge-on hydrogen bonding with nucleobases—are stronger than those with ssDNA, locking duplex-rich DNA into aggregates. Asnicar et al.^31^ observed liquid-crystalline droplets with blunt-end duplexes but isotropic droplets with unstructured single strands, a hairpin, and an overhang-containing duplex. Liquid-crystalline ordering is partly due to overly strong attraction, akin to aggregation. Co-condensates of GQ-forming constructs were either aggregates^35^ or droplets;^33, 36^ with decreasing GQ content, aggregates converted to droplets in the former case and droplet-forming propensity declined in the latter case. These tendencies stem from strong interactions of arginine and lysine with GQ (Figure 6A).
ii. *Condensate’s salt resistance.* Salt resistance grows with single-strand length, as illustrated in Figure 6C and reported in previous studies.^18, 31, 32^ However, there is disagreement on the effect of duplex content: a growing trend is found by Vieregg et al.^18^ and Asnicar et al.,^31^ whereas a declining trend is found here and by Katzir et al.^32^ The latter trend can arise when the contribution of the duplex region is overpowered by that of the single-stranded segment, with which arginine—via π–π/cation–π interactions—confers substantially higher salt resistance than lysine.^52^ Similar to our result with the 14nt-loop hairpin (Figure 4F), at elevated salt, Vieregg et al.^18^ observed an aggregate-to-droplet conversion with dsDNA while Asnicar et al.^31^ observed a liquid-crystalline-to-isotropic droplet conversion, due to weakening of protein–DNA interactions. Consistent with Figure 6A, Mimura et al.^33^ found that co-condensates of H1 with GQ are more salt-resistant than those with dsDNA, highlighting the role of multivalent cation–π capping.
iii. *Condensate dynamics.* As captured by Figure 6D, condensate dynamics slow down with increasing interaction strength and valency. Accordingly, as reported by fusion and FRAP, droplets formed with a homodimer (duplex length = 16 nt; single-strand length = 132 nt) are less dynamic than the counterparts with an unstructured single strand (length = 74 nt),^32^ and liquid-crystalline droplets formed with a blunt-end duplex are less dynamic than isotropic droplets formed with an unstructured single strand.^31^ Curiously, as noted above, H1–dsDNA droplets are more dynamic than H1–ssDNA droplets.^30^ Our explanation is that, similar to the advantage conferred by IDPs over structured proteins,^53^ ssDNA affords higher interaction valency than dsDNA, which in this case appears to override interaction strength. In support, increasing the ssDNA length (raising valency) arrests fusion whereas deleting the H1 N-terminal region (lowering valency) speeds up fusion. Conversely, the effect of interaction strength is demonstrated by faster condensate dynamics upon disrupting GQ.^33, 35^

While best known for the B-form double helix, DNA can adopt a diverse array of secondary structures—including single-stranded coils and stacks, hairpins, cruciforms, triplexes, Z-DNA, i-motifs, and GQs.^54–56^ Because these structural motifs are often directly coupled to genomic function and their stability and folding kinetics are reciprocally tuned by phase separation,^57^ our demonstration that they govern condensate phases and material properties points to a new axis of biological regulation. Furthermore, as DNA is increasingly deployed as a programmable building block, these findings open a new direction in DNA nanotechnology for engineering protein–DNA condensates with tailored physical properties.

## EXPERIMENTAL SECTION

### Materials

Salmon protamine (catalog no. P4020) and KCl (catalog no. P3911) were from Sigma (St. Louis, MO). DNA constructs (see Tables S1–S3 for sequences) were from Integrated DNA Technologies (Skokie, Illinois). All sampled were mixed in 10 mM sodium phosphate buffer (pH 7.4), which was prepared using sodium phosphate monobasic monohydrate (catalog no. 75812-274) and sodium phosphate dibasic heptahydrate (catalog no. 76348-192) from VWR. The buffer also contained 0.25 M KCl (unless at an otherwise specified concentration). All solutions were filtered using 0.22-μm pore-size filters (Millipore Sigma, catalog no. SLGPR33RS).

### UV Melting

UV melting curves were obtained using a Jasco V-770 UV spectrophotometer by measuring the absorption at 260 nm (*A*_260_) of 20 µM DNA constructs. The temperature was ramped from 15 °C to 90 °C at a rate of 2 °C/min, with a 10-second dwell at each temperature. Three replicates were measured and the average curve was fit to a two-state model^49, 50^

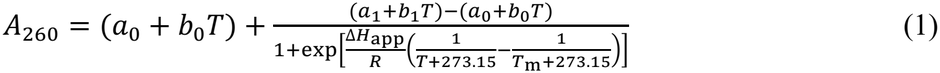

where *T* is temperature in °C, *T*_m_ is the melting temperature, Δ*H*_app_ is the apparent melting enthalpy, *R* is the gas constant, and *a*_0_+ *b*_0_*T* and *a*_1_ + *b*_1_*T* are the low- and high-temperature linear baselines, respectively. We used the same equation to fit all melting curves, regardless of whether the DNA constructs were dimeric at low temperatures, to facilitate their comparison. For a monomeric construct, the real melting enthalpy is the same as the apparent melting enthalpy; for a dimeric construct, the real melting enthalpy is approximately 1.5 times the apparent melting enthalpy.

### Circular Dichroism (CD) Spectroscopy

CD spectra were an average of five scans collected from 220 to 320 nm in a 0.1 cm path-length cuvette at a scan rate of 50 nm/min and a data pitch of 0.2 nm, on a Jasco J-1500 spectrophotometer at 20 °C. DNA concentrations were 5 µM for 25bp, c-MYC, and G-rich and 10 µM for all other constructs, in 10 mM sodium phosphate buffer (pH 7.4) with 0.25 or 2 M KCl. The raw CD data (*θ*) in mdeg was converted to per-nucleotide differential molar absorptivity via

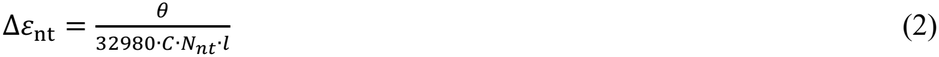

where *C, N*_*nt*_, and *l* are the DNA molar concentration, number of nucleotides in the construct, and the path length in cm.

### Brightfield Microscopy

A 2-μL aliquot of a protamine-DNA mixture was placed on a glass slide and observed under an Olympus BX53 bright-field microscope using a 40 × objective. Images were exported in .tiff format and processed using ImageJ. The following conditions apply to both this experiment and those described below: (1) the protamine concentration was fixed at 100 µM while the corresponding DNA concentration ranged from 42 to 140 µM to achieve charge neutrality; (2) the buffer was 10 mM sodium phosphate buffer (pH 7.4) plus 0.25 M KCl (or an otherwise specific salt concentration); (3) samples were studied at room temperature immediately (or at otherwise indicated time) after mixing.

### Absorbance at 350 nm as Reporter of Co-Condensation

Absorbance at 350 nm (A_350_), reporting light scattering by condensate particles, was measured using a NanoDrop 2000c spectrophotometer, in four replicates with a 2-μL sample volume each. For phase boundary determination, the concentration of one component was fixed at a chosen value (e.g., protamine at 10 µM) while the concentration of the other component was gradually reduced (e.g., DNA at 10, 5, 2, 1, and 0.5 µM) until the average A_350_ reading reached background levels. Phase boundary determination was confirmed by brightfield imaging.

For salt dissolution, samples were prepared at the following KCl concentrations: 0.15, 0.25, 0.5, 0.75, 1.0, 1.15, 1.25, 1.5, 1.75, and 2.0 M. The KCl concentration where the average A_350_ reading reached background levels was taken to be the dissolution condition. This determination was also confirmed by brightfield imaging.

### Fusion Speed of Protamine–DNA Droplets

Fusion speed was measured on a LUMICKS dual-trap C-Trap instrument as described by Ghosh and Zhou.^58^ Two droplets of equal size were trapped using an overall power of 2–10% and a split of approximately 50:50. Then, overall power was reduced to 3%, and the trap-1 droplet was moved toward the trap-2 droplet in 10-nm steps until the droplets came into contact. The trapping forces were recorded at a sampling rate of 78,125 Hz. A brightfield camera recorded the entire process; the resulting video was analyzed using ImageJ to determine the droplet radii before and after fusion. The trap-2 force trace was fit to

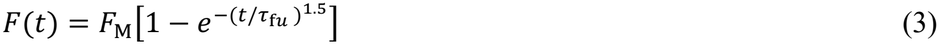

to yield the fusion time τ_fu_. For each mixture, fusion times were measured for droplet pairs of a range of equal radii (*R*). The ratio, τ_fu_/*R*, is the inverse fusion speed.

