## Supporting Tables and Figures for "DNA Secondary Structure as a Determinant of Protein–DNA Co-Condensate Material Properties"

*Correspondence: hzhou43@uic.edu


*Supporting Information*

**Table S1.** Designed homodimerizing ssDNA sequences.

| Construct | Total length[a] | Self-complementary length | Overhang length | Sequence |
| --- | --- | --- | --- | --- |
| *ssDNA (ref)* | 32 | | 32 | 5’-GAAACGCTCAGGGAAGAAGAAGATCAGCAAAG-3’ |
| *dsDNA (ref)*[b] | 25bp | 25 | | 5’-ACGTTATGGCAGTCGTTAAATTGAG-3’ |
| 10+5nt | 15 | **10** | 5 | 5’-GATC**ATTACGTAAT**T-3’ |
| 10+10nt | 20 | **10** | 10 | 5’-GATC**ATTACGTAAT**TGAAAG-3’ |
| 10+20nt | 30 | **10** | 20 | 5’-GATC**ATTACGTAAT**TGAAGAAGAAGATCAG-3’ |
| 10+30nt | 40 | **10** | 30 | 5’-GATC**ATTACGTAAT**TGAAGAAGAACAAAGGATC<br>AGTACGA-3’ |
| 20+5nt | 25 | **20** | 5 | 5’-GATC**ATTACGTAATATTACGTAAT**T-3’ |
| 20+10nt | 30 | **20** | 10 | 5’-GATC**ATTACGTAATATTACGTAAT**TGAAAG-3’ |
| 20+20nt | 40 | **20** | 20 | 5’-GATC**ATTACGTAATATTACGTAAT**TGAAGAAGA<br>AGATCAG-3’ |
| 20+30nt | 50 | **20** | 30 | 5’-GATC**ATTACGTAATATTACGTAAT**TGAAGAAGA<br>ACAAAGGATCAGTACGA-3’ |

[a]Lengths are in nt, except for the 25bp reference, where length is in bp.

[b]The sequence of Strand 1 is given and that of Strand 2 is omitted.

**Table S2.** Designed hairpin-forming ssDNA sequences.

| Hairpins | Total length | Inverted-pair length | Loop length | Overhang length | Sequence |
|---|---|---|---|---|---|
| 6nt loop | 30 | **2×10** | 6 | 4 | 5′-GATC**ATTACGTAAT**GGCCAA**ATTACGTAAT**-3′ |
| 14nt loop | 40 | **2×11** | 14 | 4 | 5′-GATC**ATTACGTAATC**AGGCATAAATCAAC**GATTACGTAAT**-3′ |

**Table S3.** Designed GQ-forming DNA sequence.

| GQ | Total length | Complemen-tary length | GQ length | Overhang length | Sequence |
|---|---|---|---|---|---|
| *c-MYC (ref)* | 24 | | 18 | 6 | 5′-TGAGGGTGGGGAGGGTGGGGAAGG-3′ |
| G-rich[a] | 20 | **8** | 12 | | 5′-GGGGGTGTGGGG**TGTGTGGG**-3′ |

[a]The sequence of the G-rich Strand 1 is given and that of the complementary strand is omitted.

**Table S4.** Thermodynamic parameters of DNA constructs from UV melting curves.

| **Construct** | $T_m$ **(ºC)** | $\Delta H_{app}$ **(kcal/mol)** |
| --- | --- | --- |
| *dsDNA (ref)* | 72.81 ± 0.07 | 128.7 ± 3.3 |
| *ssDNA (ref)* | 40.2 ± 8.5 | 9.4 ± 1.9 |
| 10+5nt | 37.77 ± 0.50 | 48.2 ± 3.1 |
| 10+10nt | 33.62 ± 0.34 | 40.7 ± 1.2 |
| 10+20nt | 31.82 ± 0.83 | 30.6 ± 1.3 |
| 10+30nt | 36.47 ± 0.22 | 41.6 ± 1.0 |
| 20+5nt | 60.22 ± 0.18 | 85.9 ± 4.8 |
| 20+10nt | 58.29 ± 0.14 | 84.2 ± 3.5 |
| 20+20nt | 57.62 ± 0.05 | 64.2 ± 0.7 |
| 20+30nt | 59.40 ± 0.14 | 70.1 ± 2.3 |
| 6nt loop | 65.36 ± 0.15 | 89.2 ± 3.7 |
| 14nt loop | 59.99 ± 0.12 | 95.2 ± 3.9 |

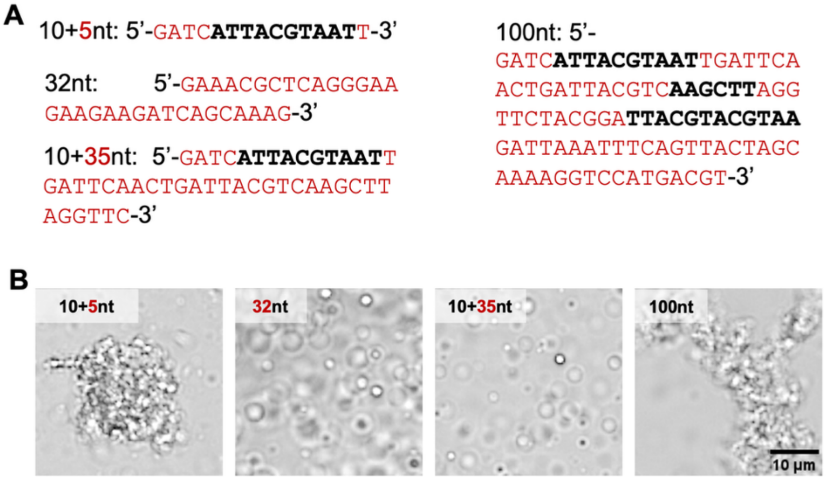



**Figure S1.** Disparate material states formed by mixtures of protamine with ssDNA sequences. (**A**) ssDNA sequences of 15- to 100-nt length. Self-complementary segments are highlighted in bold. (**B**) Brightfield images showing aggregates formed with 10+5nt and 100nt but droplets formed with 32nt and 10+35nt. The images with 10+5nt and 32nt are similar to those shown in Figure 3. Samples were prepared by mixing 100 µM protamine with DNA constructs (42 to 140 µM) at their charge-neutralizing molar ratio in 10 mM sodium phosphate buffer (pH 7.4) plus 0.25 M KCl.

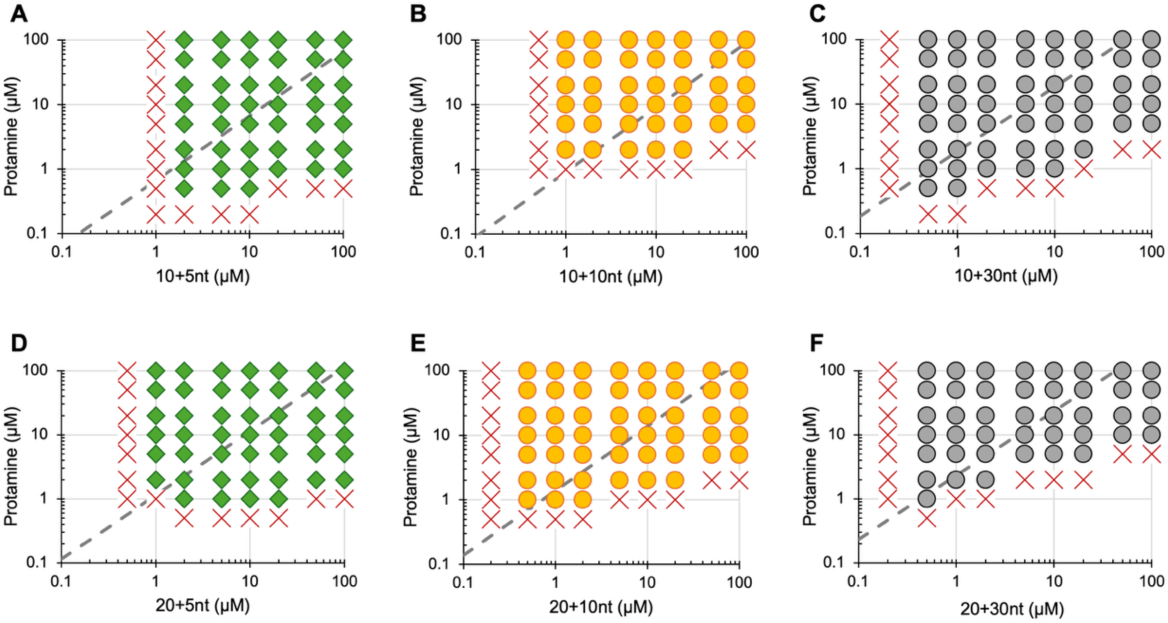


**Figure S2.** Phase diagrams of protamine and oligonucleotide mixtures in 10 mM sodium phosphate buffer (pH 7.4) plus 0.25 M KCl. (**A–C**) Three constructs in the of 10+X series. (**D–F**) Three constructs in the of 20+X series. Material states were determined by brightfield imaging, with aggregates displayed as diamonds and droplets displayed as circles. Absence of phase separation was indicated by crosses, and was confirmed by 350-nm absorbance at background levels. Dashed lines represent charge neutrality, at which the total charge of protamine and the ssDNA construct is 0.

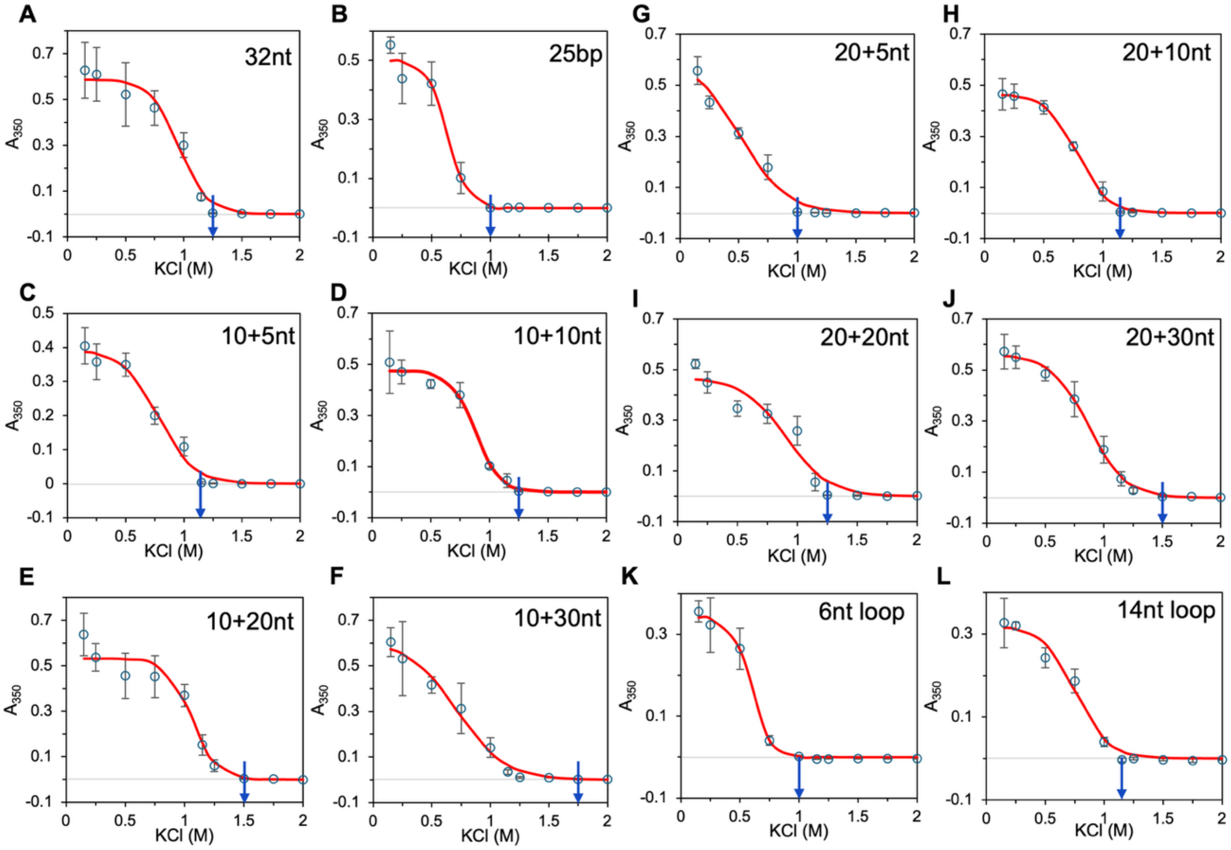


**Figure S3.** Condensate resistance to salt dissolution, as quantified by absorbance at 350 nm ($A_{350}$). The data shown here are the same as in Figure 4A–C, except raw $A_{350}$ is displayed. Error bars represent standard deviations among four replicate measurements. (**A**) 32nt reference. (**B**) 25bp reference. (**C–F**) 10+X series. (**G–J**) 20+X series. (**K, L**) Hairpins.

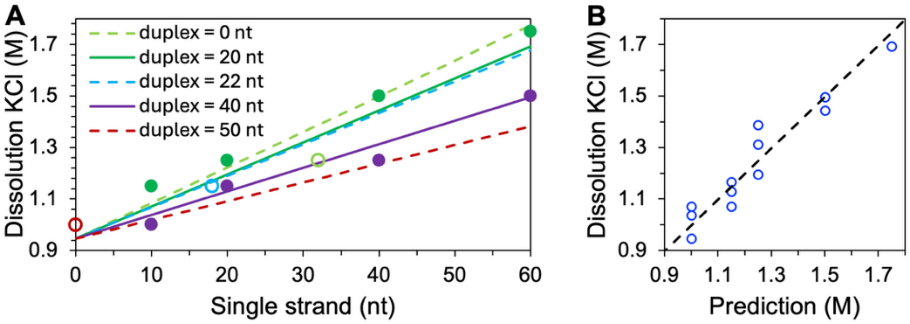


**Figure S4.** Dependence of the dissolution salt ($y$) on duplex and single-strand lengths ($x_1$ and $x_2$), modeled by a parsimonious three-parameter Gaussian–linear function: $y = y_0 + A\, x_2 \exp[-(x_1/\sigma)^2]$. (**A**) $y$ as a function of $x_2$ at five selected $x_1$ values, with the model displayed as lines and the corresponding data displayed as circles in matching colors. The total duplex and single-strand lengths are calculated according to dimers for 25bp and the 10+X and 20+X series and monomers for 32nt and the hairpins. The model reflects a linear response to $x_2$ modulated by Gaussian attenuation in $x_1$. Model quality: coefficient of determination ($R^2$) = 0.92; mean absolute percentage error = 4.5%; root mean square error = 0.06; leave-one-out cross-validated $R^2$ = 0.84. (**B**) Comparison of predicted and observed dissolution salt concentrations. The dash diagonal line indicates exact agreement.

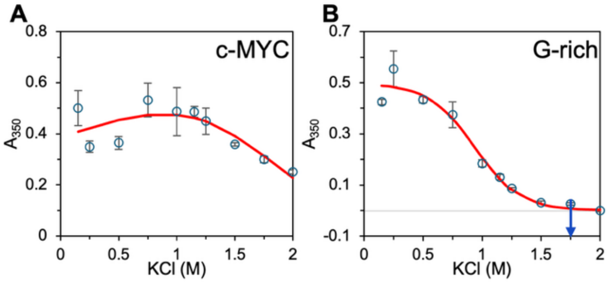


**Figure S5.** Condensate resistance to salt dissolution, as quantified by absorbance at 350 nm ($A_{350}$). The data shown here are the same as in Figure 4D, except raw $A_{350}$ is displayed. Error bars represent standard deviations among four replicate measurements. (**A**) c-MYC reference. (**B**) G-rich dsDNA.

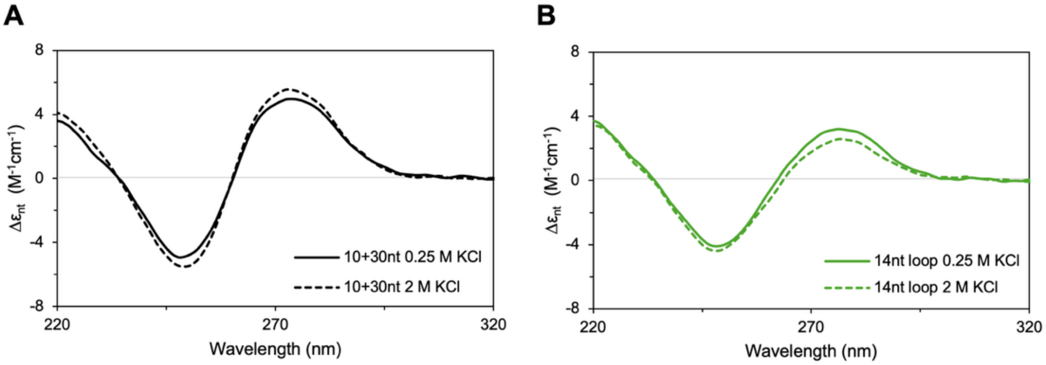


**Figure S6.** Maintenance of DNA secondary structures at 2 M KCl. The CD spectra at 0.25 M KCl are the same as shown in Figure 2D, F; those at 2 M KCl were acquired similarly. (**A**) 10+30 nt. (**B**) 14nt loop.

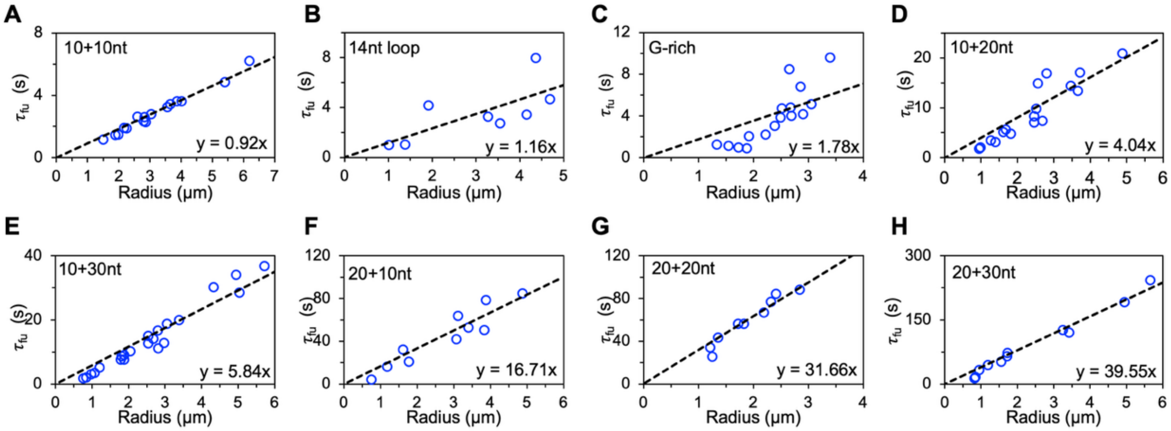


**Figure S7.** Droplet fusion times from OT-directed fusion experiments. **(A–H)** Dependences of fusion times on droplet radii, for 8 DNA constructs, ordered according to the slope, i.e., the inverse fusion speed. Panel (A) is the same as Figure 5B; the other panels are corresponding results for other DNA constricts. KCl was at 0.5 M for 14nt loop and 0.25 M for all others.

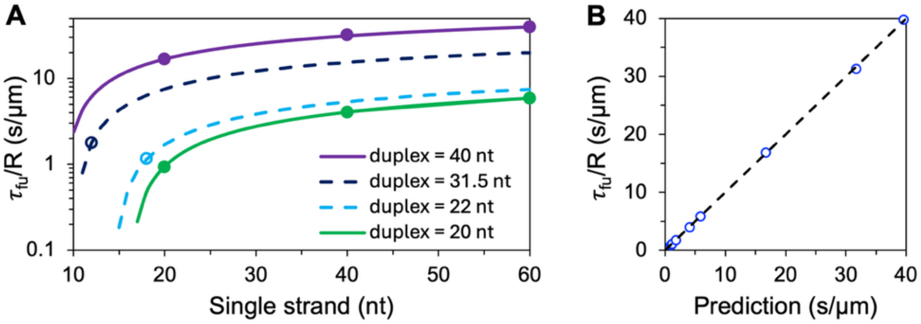


**Figure S8.** Dependence of the inverse fusion speed ($y$) on duplex and single-strand lengths ($x_1$ and $x_2$), modeled by a four-parameter cubic–logarithmic function: $y = \beta_0 + \beta_1 x_1^3 + \beta_2 \ln x_2 + \beta_3 x_1^3 \ln x_2$. (**A**) $y$ as a function of $x_2$ at four selected $x_1$ values, with the model displayed as curves and the corresponding data displayed as circles in matching colors. The total duplex and single-strand lengths are calculated according to dimers for the 10+X and 20+X series and the G-rich dsDNA construct and monomer for the 14nt-loop hairpin. The model reflects superlinear amplification in $x_1$ coupled with logarithmic growth in $x_2$. Model quality: $R^2$ = 0.9999; mean absolute percentage error = 0.87%; root mean square error = 0.17; leave-one-out cross-validated $R^2$ = 0.9979. The G-rich GQ-forming dsDNA construct is represented by $x_1$ = 31.5 nt and $x_2$ = 12 nt, assuming each nucleotide in the GQ to be equivalent to 1.29 nucleotides in a duplex. (**B**) Comparison of predicted and observed inverse fusion speeds. The dash diagonal line indicates exact agreement.
